# Dynamic nuclear polarization MAS solid-state NMR studies of the intact *Candidozyma auris* fungal cell walls

**DOI:** 10.64898/2026.12.21.775963

**Authors:** Alvis Zvirgzdins, Shubha Shridhar Gunaga, Anitra Zile, Frederic Mentink-Vigier, Alons Lends

## Abstract

The molecular architecture of fungal cell walls critically determines pathogenicity and antifungal resistance. *Candidozyma auris* (*C. auris*) is an emerging, multidrug-resistant fungal pathogen linked to healthcare outbreaks and high mortality. The fungal cell wall is a major determinant of structural integrity, host-pathogen interactions, and susceptibility to antifungal treatment. Therefore, detailed structural characterization of the cell wall is essential for understanding its role in fungal pathogenicity and antifungal resistance. Solid-state nuclear magnetic resonance (ssNMR) spectroscopy at magic-angle spinning (MAS) enables atomic-level characterization of intact fungal cell walls, and dynamic nuclear polarization (DNP) substantially boosts its sensitivity.

Here, we demonstrate the effectiveness of DNP-enhanced MAS ssNMR across four different *C. auris* samples. We systematically evaluated ^13^C enhancement factors, polarization build-up times, DNP efficiency, and ^13^C line widths. For DNP studies, samples were doped with 10 mM AsymPol-POK radical, with no externally added cryoprotectants. Various glycan regions showed substantial ^13^C signal enhancements (47-76), while polarization build-up times were 2-3 times shorter than those reported in earlier fungal DNP studies using glass-forming matrices. Comparison with conventional ssNMR spectra showed that DNP increased ^13^C line widths to only 1.9-2.2 ppm, a relatively modest resolution trade-off for highly heterogeneous biological samples. Although glycan and protein signals were readily detected, characteristic lipid correlations observed under conventional conditions remained undetectable in DNP spectra, reflecting non-homogeneous radical distribution and molecular dynamics under cryogenic conditions. Our findings establish that efficient DNP MAS enhancement can be achieved in intact *C. auris* cells without externally added cryoprotectants, providing a practical foundation for future atomic-level investigations of intact fungal or other whole-cell sample molecular architecture.

## INTRODUCTION

The incidence of fungal infections in humans is steadily increasing, posing a threat to global healthcare systems^1^. A major contributor to this crisis is the rapid emergence of *Candidozyma auris* (*C. auris*, formerly *Candida auris*)^2^, a new pathogenic species identified in 2009^3^. *C. auris* is characterized by multidrug resistance to known antifungals and the ability to persist on surfaces and to cause hospital outbreaks^4^. Structural changes in the fungal cell wall in *C. auris* have also been linked to evasion of the host’s immune system and increased virulence^5^. As many antifungal drugs target fungal cell wall synthesis and integrity, structural changes in the cell wall play a central role in drug resistance. *C. auris* has a reported mortality rate of up to 60%^6^, representing a significant clinical challenge. A key step toward developing new therapeutic strategies is resolving the molecular architecture of the intact *C. auris* cell wall at the atomic level, providing a more detailed understanding of how antifungal treatments and clinically relevant genetic mutations modulate its structure^7–9^. The high-osmolarity glycerol (HOG) signaling pathway plays a key role in cellular stress responses and cell-wall homeostasis in *C. auris*. The *hog1Δ* mutant, which lacks the *HOG1* gene, offers a valuable model to investigate how disruption of this pathway affects cell wall organisation and remodeling, particularly in response to antifungal treatment^10^. The high-sensitivity atomic-level structural studies of *C. auris* wild type (WT) and *hog1Δ* mutant exposed to one of the most efficient antifungals - caspofungin (CAS)- would provide valuable insights into cell-wall remodeling in response to genetic alterations and antifungal treatment.

Although intact fungal cell walls have been extensively investigated using various microscopy techniques, their spatial resolution is typically limited to the nm-μm resolution^11^. Solid-state NMR (ssNMR) spectroscopy at magic-angle spinning (MAS) has proven to be a non-destructive method for atomic-level structural and dynamic characterization and quantification of whole cell samples^12,13^. The cell walls of major human fungal pathogens that cause aspergillosis^14–16^, cryptococcosis^17,18^, and candidiasis^19^ were intensively investigated using ssNMR. These studies enabled the identification and characterization of major cell-wall components, including glycans, lipids and proteins, providing molecular-level insights into their architecture, dynamics and hydration across cell-wall compartments^8^. Most of these studies relied on ^13^C detection methods, which suffer from low signal-to-noise ratio (SNR) and require long (up to several days) measurement sessions with 20-30 mg of ^13^C,^15^N labelled samples. Ultra-high fields (1.2 GHz or above) have been shown to improve spectral resolution, while sensitivity gains for highly heterogeneous samples have been less pronounced^20–22^. Besides, ultra-high-field NMR spectrometers require substantial financial resources. Proton detection in ssNMR experiments can increase sensitivity theoretically by a factor of 8 compared to ^13^C detection^23^. However, in order to achieve sufficient ^1^H resolution, fast (above 60 kHz) or ultra-fast (above 100 kHz) MAS rates or additional deuteration are required, especially for highly heterogeneous samples^24,25^. Both ^1^H- and ^13^C-detected methods can provide complementary spectral information and, depending on resolution and experiment types, can have similar detection limits^26^. One of the most promising applications of proton detection in ssNMR is for biological solids available only in sub-milligram amounts^27–29^.

The SNR in NMR can be drastically enhanced using dynamic nuclear polarization (DNP)^**30–32**^. In this method, the samples are doped with a solution of molecules containing free electrons (mainly organic radicals) in cryoprotectants to form a glassy matrix at cryogenic temperatures^**33,34**^. Then, during ssNMR experiments, high-power microwave (MW) sources^**35**^ are switched on, ensuring polarization transfer from electrons to nuclei using hyperfine couplings and ^1^H-^1^H spin diffusion. As a result, the SNR in NMR spectra is drastically increased (up to 658 fold)^**36–38,12**^. The improvement in SNR can be described by the enhancement factor ε, which is based on the NMR signal intensity ratio for spectra acquired with MW on and MW off regimes (I_on_/I_off_)^**39**^. Another important DNP parameter is the buildup time *T*_*B*_, which reflects spin polarization transfer from a radical to molecules of interest via hyperfine couplings and ^1^H-^1^H spin diffusion^**40–43**^, and therefore determines the optimal recycle delay (around 1.26x*T*_*B*_) for ^1^H transfer cross-polarization (CP) based experiments. The DNP efficiency can be quantified using equation 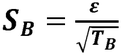. The ^13^C *T*_*B*_ values can reveal the local molecular environment and radical distribution^**47**^. DNP enhanced ssNMR spectroscopy has been applied to a large variety of biosystems^**37,48**^, including fungal cell walls^**12**^. In the pioneering studies by Prof. Wang, the fungal samples were doped with bisnitroxide-based AMUPol^**49**^ and AsymPol-POK^**50**^ radicals for effective cross-effect polarization transfer, resulting in ε in the range of ∼10-60 and *T*_*B*_ of 2-11 s at a 600 MHz/396 GHz DNP system^**14,51,52,19,53**^. These DNP performances facilitated the acquisition of natural ^13^C abundance 2D ^13^C-^13^C correlation spectra^**52**^, paving the way for multidimensional ssNMR studies of fungal samples collected directly from their natural environment without isotopic enrichment. For ^13^C, ^15^N-enriched fungal cell walls, with MAS-DNP permitted detection of glycan intermolecular contacts^**14,17,19**^, essential for fungal cell wall modelling from enhanced 2D ^13^C-^13^C/^15^N-^15^N PAR spectra^**54**^.

Despite previous efforts, detailed studies of essential DNP parameters - ε, *T*_*B*_, and ^13^C line widths remain relatively limited, making it challenging to fully define the capabilities and limitations of DNP-enhanced ssNMR spectroscopy. In this detailed study, we used 4 samples: wild type (WT *C. auris*), *hog1Δ* mutant and both samples exposed to caspofungin (CAS) treatment (WT CAS and *hog1Δ* CAS). These samples differ in cell-wall thickness (around 151-253 nm), glycan quantities and dynamics^10^. Herein, we report a comprehensive analysis of ε, *T*_*B*_, S_B_ values and ^13^C line widths. Our results indicated that the absence of cryoprotectants resulted in high (47-58) ^13^C ε for glycans, with non-uniform radical distribution. Under DNP cold-conditions the ^13^C line width comparison was only 1.9-2.2 ppm, which was the narrowest ^13^C line widths reported for fungal samples. The detailed results presented here will continue to position DNP-enhanced ssNMR spectroscopy as an essential tool for intact whole-cell sample structural studies at atomic resolution.

## 2. EXPERIMENTAL SECTION

### 2.1. Sample preparation

*C. auris* (B8441, clade I, South Asia) cells were grown overnight (200 rpm, 37 °C) in liquid RPMI-MOPS with 2% glucose (pH = 7.0). The overnight culture was diluted in 1× PBS to an OD of 0.1, and 100 µL was spread onto solid medium (∼10^5^ cells). The solid medium^**51**^ was prepared by supplementing RPMI-MOPS with 1% glucose, 1% ^13^C-glucose and 1% ^15^N-ammonium chloride (pH = 7.0, 2% agar), with or without 2 µg/mL caspofungin. Plates were incubated at 37 °C for 48 hours. After incubation, the cells were scraped off and fixed in 4% PFA for 20 minutes at room temperature. Fixed cells were then washed three times with sterile water prior to ssNMR rotor packing.

### 2.2. Conventional MAS ssNMR spectroscopy

The samples for conventional ssNMR studies were packed with a Giotto filling tool^**55**^ for 1 h at 100,000 g and 5 °C. The conventional ssNMR spectra were acquired on an 18.8 T Bruker Avance magnet using a 3.2 mm HCN MAS E-free or 3.2 mm H/F X MAS probes at 12 kHz MAS and 273 K probe temperature. The detailed parameters for all 2D spectra are described in **Table S2**.

### 2.3. The DNP-enhanced MAS ssNMR spectroscopy

The DNP samples were prepared by removing excess solvent from the *Candida auris* cell samples and mixing them with a 10 mM AsymPol-POK radical solution prepared in H_2_O. The samples were packed into 3.2 mm sapphire rotors and closed with ZrO_2_ caps. The MAS-DNP experiments were conducted at 100 K and 10.5 kHz MAS on a 600 MHz/395 GHz Bruker system with a home-built 3.2 mm HXY MAS probe at the National High Magnetic Field Laboratory (Tallahassee, FL, USA). The ^13^C ε were determined by adjusting the signal intensities based on MW_on_ (ns=16) and MW_off_ (ns=64), the ^13^C *T*_*B*_ were determined from ^1^H-^13^C CP with saturation recovery. For all ^13^C line width measurements from 2D spectra, no apodization functions were used for the direct dimension. The detailed parameters for all DNP 2D spectra are described in **Table S3**.

### 2.4. EPR spectroscopy

The sapphire rotors used for DNP studies were placed directly in an EPR tube. The continuous-wave spectra were acquired on a 9.6 GHz (X-band) Bruker EPR spectrometer.

## 3. RESULTS AND DISCUSSION

### 3.1. Sample preparation and DNP performance

The *C. auris* samples for ssNMR studies were prepared from solid medium^**51**^ in the presence or absence of 2 µg/mL CAS. After 48 h cell growth, we harvested, fixed and washed the samples. For DNP studies, we doped all *C. auris* samples with 10 mM AsymPol-POK radical^**50**^ . We avoided using an exogenous cryoprotectant, as cell-wall glycans can provide intrinsic cryoprotection and prevent radical aggregation. This approach simplifies fungal sample preparation and maximizes the sample volume inside an ssNMR rotor^**56,57**^.

To assess biradical dispersion across the DNP samples and incorporation in fungal cells, we recorded continuous-wave (CW) electron paramagnetic resonance (EPR) spectra (**Figure 1A**). All studied samples exhibited similar EPR line shapes, confirming good radical dispersion and stability^**58**^ within intact fungal cell walls.

**Figure 1.**
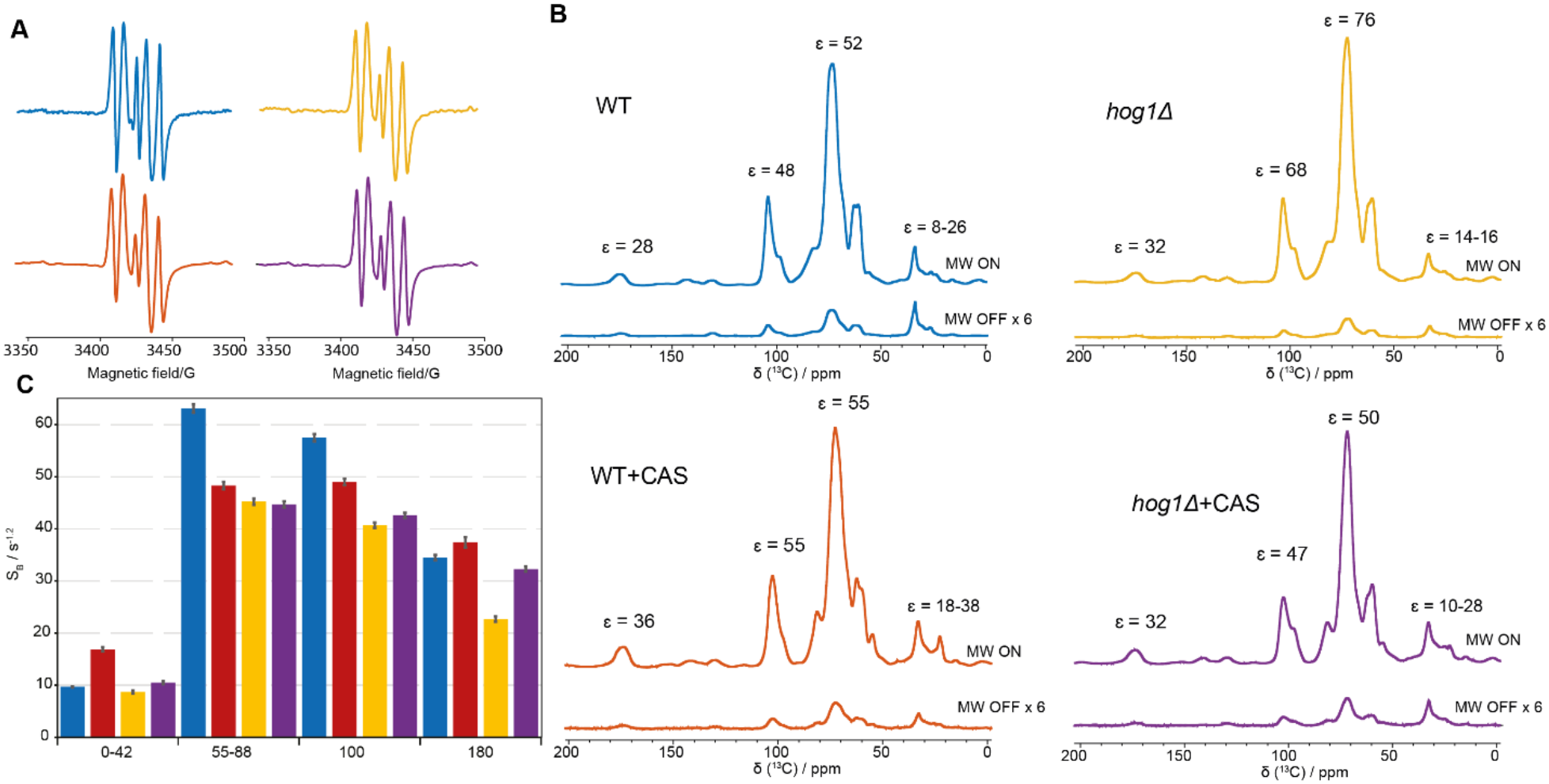
A - the CW EPR spectra of *C. auris* samples (blue - WT, red - WT CAS, yellow - *hog1Δ*, purple - *hog1Δ* CAS), B - ^1^H-^13^C CP spectra of all samples with ε values for corresponding ^13^C spectral regions. The intensities in all MW_off_ spectra were increased by a factor of 6. C - DNP efficiency S_B_ for different spectral regions.

From 1D ^1^H-^13^C CP spectra in the MW_on_ and MW_off_ regimes, we calculated ^13^C spectral region-specific ε (**Figure 1B**), which was non-uniform across all four studied samples.

For the glycan C1 region (around 100 ppm) ε ranged from 47-68, while for the glycan C2-C6 (62-82 ppm) region, ε was 50-76. The 0-42 ppm region in the ^13^C spectra was dominated by the peaks originating from the chitin -CH_3_ group (23 ppm) and protein aliphatic side-chains, therefore, ε was smaller and had a higher range (8-38). For methyl-bearing groups, ε was lower due to faster *T*_1_ of methyl groups, originating from relatively rapid rotations^**59**^, still present at cryogenic temperatures^**60**^. The bulk ^13^C ε of carbonyl groups from chitin and proteins was lower than C1-C6 but higher compared to the -CH_3_ groups and aliphatics of protein (**Figure 1B**). The observed differences in ^13^C region specific ε indicated non-uniform radical distribution in our fungal cell walls. We fitted the experimental build-up curves with stretched-exponential functions^**61,62**^ to extract the ^13^C *T*_*B*_ values (**Figure S1**). The resulting *T*_*B*_ values ranged from 0.7 to 3.0 s, uniformly across all spectral regions (**Figure S1**). The DNP efficiency (S_B_) values were slightly higher for glycans in the WT sample (**Figure 1C**). Fungal cells exposed to CAS had higher S_B_ in the carboxyl-group spectral region **(Figure 1C)** due to higher chitin amounts. Comparable ^13^C ε values for glycans and protein ^13^C spectral regions were reported for other fungi, prepared in glassy media, yet, in our case, without added cryoprotectants^**14,52,19,17**^. The *T*_*B*_ were shorter by a factor of 2-3, improving DNP efficiency in the same field DNP systems. For bacterial biofilms^**63**^, more uniform ^13^C ε values were reported, indicating a more homogeneous radical distribution than in *C. auris* fungal cells.

Overall, our results demonstrated the feasibility of achieving efficient ^1^H-^1^H spin diffusion under DNP conditions for highly heterogeneous cellular samples, in the absence of a glassy matrix. Another advantage of omitting externally added cryoprotectants is the absence of background peaks in ^13^C-detected spectra, especially for samples with natural ^13^C abundance, simplifying the spectral interpretation.

A similar DNP sample preparation approach (omitting exogenous cryoprotectants) using the 10 mM AMUPol radical, in pure D_2_O or in a mixture with H_2_O, was applied for DNP ssNMR studies of more rigid and chemically less active rice and cellulose samples for natural ^13^C abundance^**64–67,63**^. In these studies, the samples were additionally ball-milled for more uniform radical distribution, resulting in ^13^C ε=5-113 and *T*_*B*_=1.4-2.77 s. For the mammalian cells with 20 mM AMUPol in deuterated phosphate buffer solution, only ^13^C ε of 20 and ^13^C *T*_*B*_ of 6.0-8.0 s were reported, leading to low DNP efficiency^**68**^. In this study, to the best of our knowledge, we demonstrated high DNP performance (**Figure 1B**) in intact fungal systems for the first time.

### 3.2. Molecular identification

We have previously identified all major glycans within 4 studied samples^10^. The rigid cell-wall consisted of β-1,3-glucan and chitin, and flexible outer cellular compartments were constituted of 1,2-and 1,6-mannan, glucose and galactose. Exposure to CAS for both WT and *hog1Δ* mutant reduced the amounts of β-1,3-glucan and increased chitin.

At cryogenic temperatures, molecular motions are reduced^69,70^, potentially allowing simultaneous probing of both rigid and flexible compartments using ^1^H-^13^C CP-based pulse sequences in a DNP setup. Consequently, the DNP-enhanced 2D CP-INADEQUATE spectrum might exhibit ^13^C-^13^C correlations similar to those in direct pulse (DP) and CP-INADEQUATE spectra acquired with a conventional ssNMR setup. **Figure 2A-D** shows the overlay of all 3 INADEQUATE spectra. As expected, the 2D ^13^C-^13^C correlations were more overlapping in DNP spectra, due to additional line broadening, complicating unambiguous identification of molecules, especially for glycans in the 60-100 ppm region (**Figure 2A-D**). Despite this, the spectral dispersion in INADEQUATE spectra was sufficient to identify most of the glycans in DNP samples that were previously reported in DP- and CP-based 2D spectra using conventional ssNMR.

**Figure 2.**
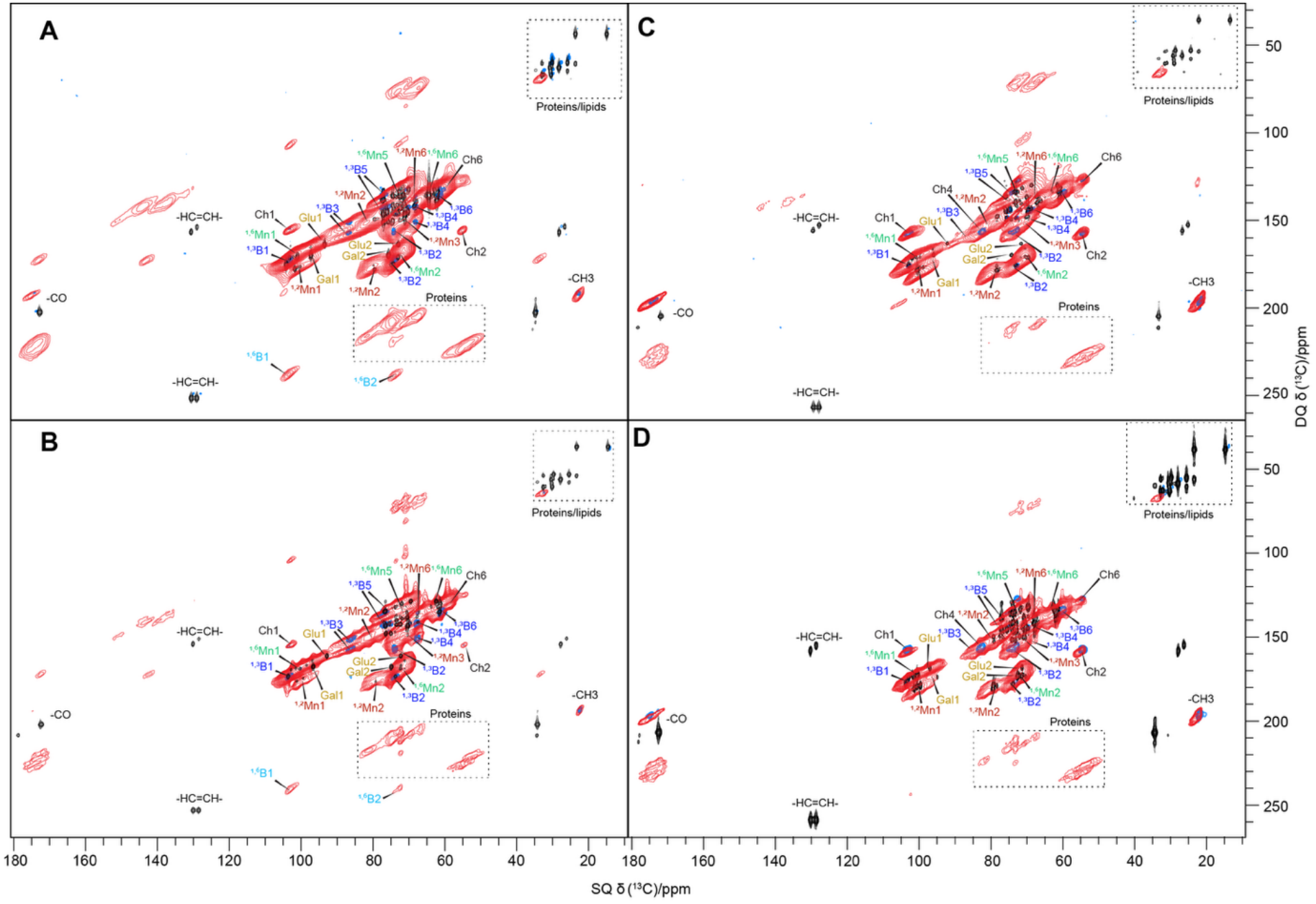
The spectral overlay of 2D INADEQUATE ssNMR spectra. Red - DNP CP, black – conventional DP, blue - conventional CP. A - WT, B - WT CAS, C - *hog1Δ*, D - *hog1Δ* CAS.

Additionally, DNP 2D CP INADEQUATE spectra revealed strong correlations of β-1,6-glucan in WT and *hog1Δ* CAS samples (**Figure 2A** and **2D**), which were not present in any conventional 2D CP and DP INADEQUATE spectra. All assigned ^13^C chemical shifts for cell wall glycans in all samples are shown in **Table S1**.

The chemical shift dispersion in DNP CP 2D 20 ms DARR spectra (the overlay shown in **Figure S2A-D**) was sufficient only to identify a few correlations for β-1,3-glucan and chitin. The spectral overlap in 2D DARR spectra was also pronounced in the region of 0-40 ppm corresponding to protein aliphatic side chain correlations^71,72^ (**Figure S3**). In contrast, in conventional ssNMR, we observed only a few protein correlations in the same spectral region (**Figure S3**). For the *C. auris* cell walls these could be mannoproteins^73^. We note that in the protein ^13^C spectral regions for aromatic side chains (120-140) and Arg Cζ (160 ppm), ^13^C resonances for DNA bases (**Figure 1B**) under DNP conditions could also be observed^74,62^. For fungal cells, this could be extracellular DNA^75^, as ^13^C peaks from intracellular DNA might not be enhanced by DNP, due to their location inside the cell membrane. In general, lower ε values are expected for nucleic acids due to their intracellular localization, potentially beyond the limits of spin-polarization transfer from radicals, which may not overcome intrinsic nuclear relaxatio^76^.

Notably, under DNP conditions in 1D ^1^H-^13^C CP and 2D CP-INADEQUATE spectra, we didn’t observe characteristic lipid correlation peaks, which are well distinguishable in the conventional ssNMR 1D DP ^13^C and 2D DP-INADEQUATE spectra (**Figure S5** and **S6**). Previous ssNMR studies reported identification of triacylglycerol (TAG) lipids in intact *A. fumigatus* and *C. neoformans*^**18,77**^ and, POPC and POPG phospholipids in *A. sydowii*^**72**^ fungal cells. These previously reported lipids in fungal samples were identified using INEPT- or DP-based ssNMR experiments, indicating high lipid mobility within cells. The TAG lipids can accumulate as droplets within the endoplasmic reticulum in fungal cells. For all *C. auris* samples in this study, we observed the same ^13^C chemical shift pattern^**15**^, especially for sp2-hybridized carbons at double bonds in lipid chains, in the conventional ssNMR DP-INADEQUATE spectrum (**Figure S6**), confirming the presence of the same flexible TAG lipids in *C. auris* samples as in other intact fungal species. For WT *C. auris*, we also identified substantial amounts of TAG lipids in rigid cellular compartments from the 2D CP-INADEQUATE spectrum (**Figure S6**) and 1D ^1^H-^13^C CP spectrum (**Figure S4**).

We also found much smaller amounts of lipids in the *C. auris hog1Δ* CAS sample, but no traces in the other studied samples (**Figure S4**). At least 568 lipid species were previously identified by MS spectrometry analysis from *C. auris* extracts^**78**^, and TAG and sterol ester lipids were among the most abundant^**79**^. In mobile domains of fungal cells, lipids can account for even up to 9-57% of the total molecular composition and only 3-4% in rigid domains^**80,16**^. Sterol esters in fungal cells have been reported only by ssNMR studies of specific cell-wall glycan-deficient *C. neoformans* strains, where detectable amounts of sterol esters in ssNMR samples were increased^**77**^. In general, lipid detection using ssNMR methods is also limited by lipid dynamics. Lipid chains undergoing intermediate motion may become invisible in ssNMR experiments due to fast T_1_ρ and T_2_ relaxations^**81**^, quenching the ^1^H-^13^C polarization transfer in CP and INEPT based experiments. Under our DNP conditions, we could not unambiguously identify any characteristic lipid signals in 2D CP-INADEQUATE (**Figure S6**) for all 4 samples. This observation might indicate that lipids within the fungal cell-wall were naturally located beyond the polarization range of the 10 mM AsymPol-POK biradical. Molecular motions from fast to intermediate timescales at cryogenic temperatures can also induce line broadening^**69**^ below the detection limit. A previous report for lipid nanoparticles indicates a bulk ^1^H ε of 25-35 with *T*_*B*_ of 4-9 s^**82**^, while for lipid membranes with a doped or anchored radical, ^13^C ε=6-26 with *T*_*B*_=1.4-8.0^**83,84**^, depending on site-specific carbons. In those reported studies, lipid-rich species were used, which, due to the higher lipid content in the samples, naturally favour higher DNP signal enhancements. In MAS-DNP ^1^H-^13^C CP 1D spectra of whole bacterial and mammalian cells, lipid -CH_2_- peaks were detected^**85–87**^, indicating relatively high lipid content.

Reaching higher ε in DNP ssNMR spectra of inner cellular compartments is possible, either via increasing the polarization distribution of the radical^88^ or by selectively targeting radicals within the cell wall. The latter would require a custom synthesis of radicals with a naturally cell wall anchoring molecule. With bimodal radicals in human cells, for selected biomolecules, ε of only around 20 was reached, with a long *T*_*B*_ of around 5-11 s^47,89^. Besides, bimodal radicals are not yet commercially available and are difficult to synthesize. Another option would require more efficient radical doping with fungal cells, possibly feasible for lyophilized and/or ball-milled fungal cells before radical impregnation. However, these procedures will detrimentally affect the integrity of fungal cells^90^, leading to loss of structural and dynamic information from studies of intact cells. From a MAS-DNP equipment perspective, a promising approach to increase ε is to conduct ssNMR experiments at ultra-low (<<100 K) temperatures^40,59,91,92^. Also, longer nuclear relaxation times would enable relayed DNP experiments to study ^1^H-^1^H spin diffusion across larger specific cellular compartments. Previously, for model polymer particles, a 5-200 nm range of spin diffusion has been reached^61,93,64^. The cell-wall thickness for the *C. auris* samples studied here was 151-253 nm^10^, which might enable relayed DNP experiments^61,76^; however, sufficiently long relaxation times, high spectral resolution and more uniform radical distribution at DNP conditions would be required for these experiments to probe different fungal cellular compartments.

### 3.3 The ^13^C line widths

One of the main limiting factors for wider DNP applications in biological systems is severe inhomogeneous line broadening caused by cryogenic temperatures^**94,70**^. Additionally, paramagnetic relaxation effects (PRE) of the radical can contribute to line width broadening if used at high concentration^**95–98**^. First, we compared ^13^C line widths for rigid β-1,3-glucan and chitin for all samples at the conventional ssNMR conditions (shown in **Figure 3**). All samples displayed median values around 0.65-0.90 ppm. Addition of CAS for both WT and *hog1Δ* mutants caused a slight increase in ^13^C line widths, possibly due to an additional increase in heterogeneity. For all 4 samples, the narrowest ^13^C line widths (0.66±0.07 ppm) were for the methyl groups of chitin due to high rotational freedom. Reported ^13^C line widths for rigid cell-wall glycans in CP-based experiments were around 0.4-1.0 ppm^**14,52,15,21**^, indicating comparable heterogeneity with other fungal samples studied in a conventional ssNMR setup.

**Figure 3.**
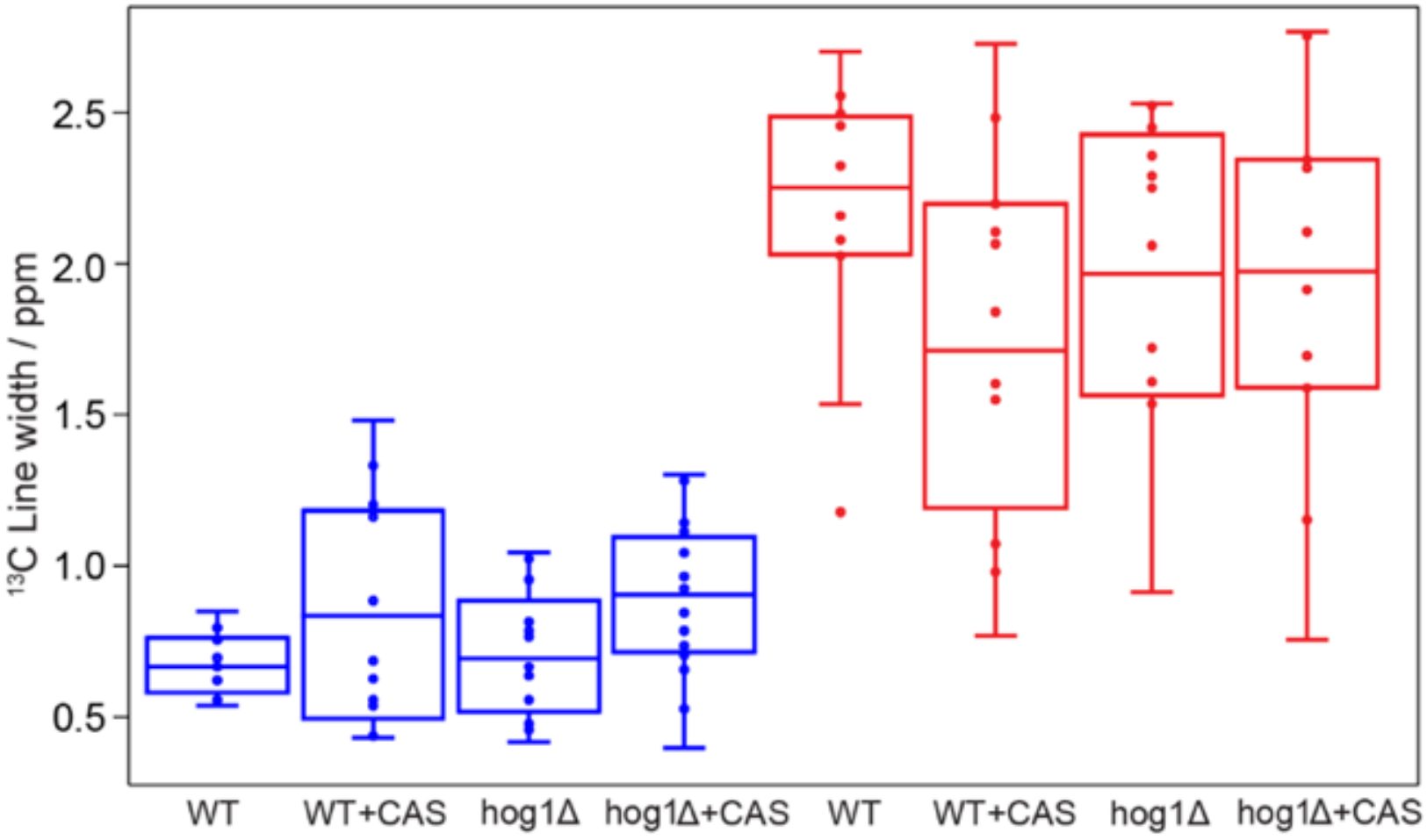
The box plots for ^13^C line widths in ppm: blue- conventional ssNMR, red - DNP conditions.

Due to high peak overlap in DNP-enhanced spectra, we could only extract ^13^C line widths for a couple of 8-11 correlation peaks from β-1,3-glucan and chitin in DNP 2D CP INADEQUATE spectra (**Figure 2A-D)**. The 1D traces used for ^13^C line widths measurements are shown in **Figure S7**. For *C. auris* samples that were used in this study, ^13^C line widths increase only to 1.8-2.2 ppm or by a factor of 2.1-3.1 compared to ^13^C line widths at conventional ssNMR under DNP conditions, indicating high structural homogeneity for intact fungal samples. The cell-wall chitin also retained narrower ^13^C peaks compared to β-1,3-glucan in DNP samples. The chitin methyl group ^13^C line widths broadened by only around 10%, indicating highly preserved chitin crystallinity^**99**^ within cell walls under DNP conditions. These relatively narrow chitin methyl ^13^C line widths caused a larger line width deviation for the DNP samples (**Figure 3**). Previously, Fernando *et al*^**52**^ reported a factor of 3-4 in ^13^C line width increase for glycans at the same magnetic field for unlabelled *A. fumigatus* and *C. albicans* samples. For unlabelled bacterial biofilms, ^13^C line broadening of only around 1 ppm was reported^**63**^, indicating higher homogeneity compared to fungal cell walls. A factor of 3-4 increase was reported for glycans in cotton and plants, which is attributed to a higher degree of structural rigidity of these systems^**100,65**^. Based on the literature, we obtained among the narrowest reported ^13^C line widths for fungal cells under DNP conditions.

Under cold MAS-DNP conditions, spectral resolution improvements might be achieved by using localized radical incorporation with difference spectroscopy^101^ and increasing the NMR field^98^ for higher peak dispersion. Recently, the combination of ^1^H detection in the fast MAS regime (40 kHz) with high-field DNP achieved high sensitivity and good ^1^H resolution under cryogenic conditions for methyl regions of highly deuterated model proteins^102^ and protonated small organic molecules^103^. For highly heterogeneous systems, such as whole cells, ^1^H line widths will be more inhomogeneously broadened than ^13^C, due to strong ^1^H-^1^H dipole interactions^24,25^, severely complicating unambiguous interpretation of ^1^H-detected spectra. Moreover, at high-field NMR (18.8 T) DNP systems, *T*_*B*_ will increase^40^, prolonging ssNMR experimental times. However, the substantial gains in resolution might leverage that.

### CONCLUSION

Here we conducted comprehensive research on ^13^C ε, *T*_*B*_, and line widths in four *C. auris* DNP samples. Fungal cell sample preparation with 10 mM AsymPol-POK radical in the absence of cryoprotectants led to overall efficient DNP performance. Under DNP conditions, additional glycan and protein resonances can be observed. However, fungal lipid signals remained undetectable in the DNP spectra, possibly reflecting their spatial location outside the radical-incorporated regions of the *C. auris* cell wall or intrinsic lipid dynamics. For sample preparation, we managed to achieve ^13^C ssNMR line widths under DNP conditions of only around 1.9**-**2.2 ppm, indicating relatively high structural heterogeneity for intact fungal samples. Further development of new sample preparation schemes, spectral acquisition schemes and DNP hardware will lead to narrower line widths in ssNMR spectra with high DNP performance, enabling multidimensional ssNMR studies at atomic resolution for intact whole-cell samples from various species.

## Data availability

The raw NMR and EPR datasets used in this study are available in the Zenodo database with DOI number 10.5281/zenodo.25450943.

## ASSOCIATED CONTENT

The supporting information is available free of charge. It contains detailed NMR spectral acquisition parameters, assigned chemical shifts, build-up curve fits and full 1D and 2D spectra.

## AUTHOR INFORMATION

### Authors

Alvis Zvirgzdins - National Institute of Research and Innovation, Aizkraukles street 21, LV-1006, Riga, Latvia and Faculty of Medicine, and Life Sciences and University of Latvia, Jelgavas street 1, LV-1004, Riga, Latvia

Shubha Shridhar Gunaga – National High Magnetic Field Laboratory, Florida State University, Tallahassee, FL, USA

Anitra Zile - National Institute of Research and Innovation, Aizkraukles street 21, LV-1006, Riga, Latvia and Faculty of Medicine and Life Sciences, and University of Latvia, Jelgavas street 1, LV-1004, Riga, Latvia

Frederic Mentink-Vigier - National High Magnetic Field Laboratory, Florida State University, Tallahassee, FL, USA, and Department of Chemistry and Biochemistry, Florida State University, Tallahassee, Florida, USA

### Notes

The authors have declared no competing financial interests.

## ACKNOWLEGMENTS

This research is funded by the Latvian Council of Science, project No. lzp-2023/1-0312 “Characterisation of fungal cell wall architecture using solid-state nuclear magnetic resonance spectroscopy at fast spinning regime.” The DNP ssNMR measurement time was supported by the H2020 project 101008500 “PANACEA”. The National High Magnetic Field Laboratory (NHMFL) is funded by the National Science Foundation Division of Materials Research (DMR2128556) and the State of Florida. A portion of this work was supported by National Institutes of Health Grant RM1 GM148766. We thank Prof. Patrick Van Dijck from KU Leuven (Belgium), for providing *C. auris* strains.

## For table of contents use only

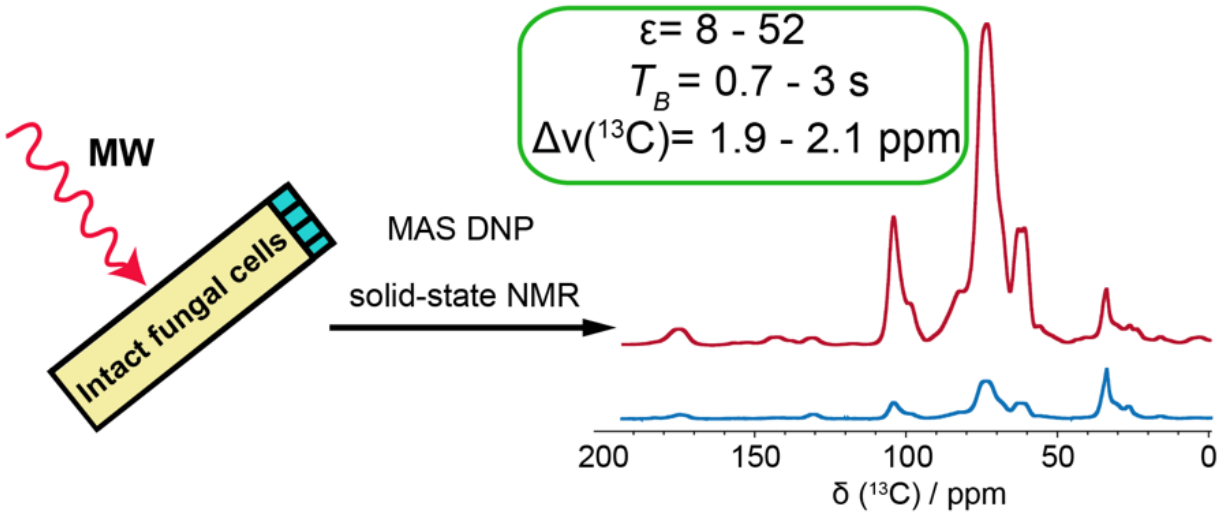

